# Evaluation of Topical Particle-Hydrogel Ocular Delivery Systems for Protein Delivery to the Posterior Segment

**DOI:** 10.64898/2026.12.11.773313

**Authors:** Phillip A. Harding, Xin Fan, James H. Westbay, Hend Abdelmohsen, Morgan V. DiLeo

## Abstract

**Purpose:** Intravitreal injections (IVTs) are the clinical standard for retinal disease, however repeated in-clinic injections can reduce patient compliance. Topical eye drops are a convenient alternative, but physiological barriers limit their delivery to the retina. We developed a topical particle-hydrogel (tPH) platform to determine whether a topically applied model protein, ovalbumin, can reach posterior ocular tissues.

**Methods:** Ovalbumin-loaded poly(lactic-co-glycolic acid) (PLGA) microparticles and zeolitic imidazolate framework-8 (ZIF) nanoparticles were embedded in a thermoresponsive poly(N-isopropylacrylamide) hydrogel. We characterized the formulations in vitro and compared ovalbumin biodistribution in rabbits after a single topical tPH application with that after IVT.

**Results:** Particle embedding did not substantially alter hydrogel gelation, allowing easy application into the lower fornix. After a single tPH application, ovalbumin was detected in the vitreous humor and retina-choroid at 1 and 3 days, and in the untreated contralateral eye. Seven days after application of Nile Red-labeled ZIF/gel, fluorescent puncta were observed in the sclera of treated eyes, although autofluorescence precluded definitive assessment of transport.

**Conclusions:** A single tPH administration produced measurable ovalbumin in posterior ocular tissues, with higher early concentrations from the PLGA formulation and substantial distribution to the contralateral eye. These findings are a step toward a topical alternative to IVTs that warrants further investigation.

**Translational Relevance:** This study provides preliminary in vivo evidence that a single application of a topical particle-hydrogel can produce measurable protein exposure in posterior ocular tissues; efficacy studies with therapeutic proteins are needed.

## Introduction

Current clinical methods to administer vision-preserving medication to the retina are primarily given via frequent and invasive intravitreal injections. These injections, while effective, present a small fraction of surgical and infection risks^1,2^ that, compounded with patient sentiment around injections^3–6^, have led to a steady decline in patient compliance and real-world outcome disparities from clinical trials.^7–9^ Development of new administration modalities have preferentially focused on reduction of injection frequency through the approval of gene therapies and long-lasting injectable ocular implants.^10,11^ However, topical eye drops, preferred by 76% of patients undergoing treatment for retinal disease^4^, have seen little development and use in the clinic.^12,13^

Topical ocular delivery to the retina offers a convenient and familiar alternative yet remains a significant challenge due to selective permeability of molecules through the ocular surface and short intraocular half-lives of molecules that do absorb.^12,14^ An eye drop, when applied properly, interacts first with the tear film and is cleared quickly through the lacrimal drainage ducts. A small percentage of the formulation is retained on the ocular surface and must pass through different layers of collagenous tissue and internal fluid clearing mechanisms to reach the retina.^15^ Molecules of different molecular weight and surface charge can take two routes to reach the intraocular space: transcorneal or transscleral routes.^16–18^ Small, positively charged molecules (<500 Da) permeate easier through the cornea^19,20^, while large, negatively charged molecules (<150 kDa) permeate easier through the sclera.^16,21^ It is estimated that 5% of a topical dose is bioavailable within the eye^15^, and 0.001% of that dose reaches the retina.^22^

As a result, the main limitations of topical ocular delivery to the retina are ocular surface retention and intraocular bioavailability. To overcome these challenges, researchers have used nanotechnology^23,24^, permeation enhancers^25–28^, and anti-aggregate formulations^29,30^ to improve transcorneal and/or transscleral permeability of small and large molecules. These methods take advantage of the selectivity of each tissue barrier and results have shown improvements in protein accumulation in the vitreous humor and retina. However, frequent topical administration is still required and, combined with a lack of education on proper administration technique, may introduce additional risks and challenges.^31^ Indeed, topical administration is well understood to be associated with poor patient adherence rates in both frequency of drop administration and technique.^32^ These limitations motivate the development of topical delivery systems capable of improving ocular surface residence time and posterior segment exposure.

Recent developments in topical delivery systems have used hydrogels to increase ocular surface residence time and provide sustained release of drug molecules.^33,34^ These hydrogels have been used in the form of microneedles and contact lenses loaded with drug that are released as the hydrogel degrades.^35–37^ With the addition of embedded nano-/microscale particles into hydrogels, drugs can be protected and their release can be further controlled. Prior studies demonstrate the validity of topical hydrogel/particle delivery for single drugs and combinations for a wide range of ophthalmic diseases.^38,39^ This study uses similar methodology to evaluate protein delivery to the retina, building upon the significant body of literature describing injectable systems to deliver proteins and peptides to the retina.^40–42^.

In this study, two separate particle formulations are evaluated for ocular biodistribution in a healthy animal model. The two ovalbumin-loaded particle formulations, a poly(lactic-co-glycolic acid) (PLGA) microparticle and a zeolitic imidazolate framework-8 (ZIF) nanoparticle, were embedded into a thermoresponsive poly(N-isopropylacrylamide) hydrogel and applied into the lower cul-de-sac of one rabbit eye as an eye drop. The favorable drug delivery properties of PLGA-based systems have been well-established^38,39,43–45^ and serve as a practical baseline for evaluating the potential of MOFs as ocular delivery vehicles. MOFs have shown exceptionally high loading, tunable release, and the potential for protein stabilization.^46,47^ Our prior work in this area in particular highlights the potential for zeolitic imidazolate (ZIF) MOFs as drug delivery vehicles in the eye^47^, which we explore further herein. The long-term biodistribution of ovalbumin was quantified in the aqueous humor, vitreous humor, retina-choroid complex, and plasma. We hypothesized that embedding protein-loaded particles within a thermoresponsive hydrogel would increase ocular surface residence time and enable measurable posterior-segment exposure following topical administration. Here, we report a side-by-side comparison of two separate topical particle-hydrogel (tPH) formulations in vitro and in vivo toward the future goal of achieving topical protein delivery to the posterior segment.

## Methods

Materials and reagents were obtained from Sigma Aldrich (St. Louis, MO, USA), unless otherwise noted.

### Particle Fabrication and In Vitro Characterization

### Ovalbumin PLGA Microparticle Fabrication

Poly(lactic-co-glycolic acid) (PLGA) microparticles (MP) were fabricated using a water-in-oil-in-water double emulsion method. Briefly, 100 mg PLGA (MW 24-38 kDa; viscosity 0.32-0.44 dL/g; ratio 50:50; ester terminated) was dissolved in 2 mL of dichloromethane. For unloaded blank MP, 200 µL deionized water was added to form the primary emulsion. For ovalbumin-loaded MPs (ovaMP), 200 µL of 50 mg/mL ovalbumin solution in water was added to form the primary emulsion. The primary emulsion was then sonicated for 10 seconds at 45% amplitude using a probe sonicator (EpiShear, Active Motif, Carlsbad, CA, USA) followed by homogenization in 60 mL of 2% polyvinyl alcohol (PVA) (Polysciences, Warrington, PA, USA) for 1 minute at 3500 rpm (Silverson Machines, Inc., East Longmeadow, MA, USA) to create a secondary emulsion. The resulting double emulsion was added to 80 mL of 1% PVA and stirred at 600 rpm for 3 hours to allow for solvent evaporation.

MP purification was achieved by washing with deionized water, centrifuging samples at 1000 rpm for 5 minutes, removing the supernatant, and resuspending the resulting pellet in fresh DI water. All samples were washed a minimum of three times prior to final resuspension in deionized water, flash freezing in liquid nitrogen, and lyophilizing for a minimum of 72 hours (ATS Scientific Products, Warminster, PA, USA).

### Ovalbumin ZIF Nanoparticle Fabrication

ZIF nanoparticles were synthesized in aqueous solutions at room temperature as described elsewhere.^47,48^ In brief, 1.16 g zinc nitrate hexahydrate (Zn(NO_3_)_2_·6H_2_O) was dissolved in 8 mL deionized water. In another beaker, 22.70 g 2-methylimidazole was dissolved in 80 mL deionized water under stirring. The zinc nitrate solution was added dropwise to the imidazole solution, and the solution turned cloudy. The reaction mixture was left for 5 minutes under stirring at 600 rpm and then collected by centrifugation and washed with deionized water 3 times. After washing, the material was freeze-dried for a minimum of 24 hours to ensure removal of excess water from pores. To encapsulate ovalbumin in ZIF (ovaZIF), 1 g ovalbumin was dissolved in the imidazole solution, and the above procedure was followed.

### Particle Characterization

After particle fabrication, particles were characterized by shape and size. For MP and ovaMP, particles were observed under a scanning electron microscope (JEOL JSM 6335F SEM) (JEOL, Ltd, Peabody, MA, USA), while ZIF and ovaZIF were observed under transmission electron microscopy (JEOL 1400-FLASH 120kV TEM).

### Ovalbumin Encapsulation & Release Assessment

Protein loading and encapsulation efficiency was determined by dissolving 5 mg ovaMPs in 1 mL 1M NaOH. Once dissolved, 1 mL 1 M HCl and 1 mL deionized water were added, for a total volume of 3 mL. For ovaZIF, 500 µL of the wash solution between each washing and centrifugation step were taken and analyzed for free ovalbumin. Ovalbumin encapsulation efficiency and loading were determined using a Pierce Micro BCA Protein Assay kit (Thermo Fisher Scientific, Waltham, MA, USA), where blank-normalized absorbances were used to interpolate concentrations.

For release tests, 10 mg of MP, ovaMP, ZIF, and ovaZIF were suspended in 500 µL of 1X phosphate buffer solution (PBS), pH 7.4 (Thermo Fisher Scientific, Waltham, MA USA). Samples were incubated on a tube rotator at 37 °C. At predetermined time points (hourly for the first 8 hours, then daily for 7 days), samples were centrifuged at 1000 rpm for 5 minutes or 6500 rpm for 10 minutes for MPs and ZIFs, respectively, and the supernatant was collected. Fresh, pre-warmed PBS was added to the remaining sample, resuspended, and then returned to incubator to maintain sink-like conditions. Samples were frozen until the end of the assessment. The mass of ovalbumin released was measured using a Pierce Micro BCA Protein Assay kit (Thermo Fisher Scientific, Waltham, MA USA).

### Fabrication and Characterization of Particle-Hydrogel System

Free radical polymerization of N-isopropylacrylamide (NIPAAm) was initiated by adding 50 µL 100 mg/mL ammonium persulfate and 20 µL tetramethylethylenediamine (TEMED) to 500 mg NIPPAm in MilliQ water. The solution was mixed well and allowed to polymerize overnight at 4 °C. Unreacted TEMED and APS were removed from the synthesized poly(N-isopropylacrylamide) (pNIPPAm) by repeated washing in excess MilliQ water warmed to 37°C. The polymer was flash frozen in liquid nitrogen, lyophilized for 48 hours, and stored at 4°C before rehydration. For further studies of the topical delivery system, a 9% w/v gel was synthesized via rehydration of lyophilized pNIPAAm in water with the addition of polyethylene glycol (PEG, MW 200 kDa) at a ratio of 1 mg:1 mL:1 µL, respectively. The hydration process occurred over 2 days under gentle rocking at 4 °C.

After hydrogel fabrication, tPH formulations were prepared. For the subsequent studies, ZIF and ovaZIF were resuspended in pNIPAAm at 1% w/v and 10% w/v, and MP and ovaMP were resuspended in pNIPAAm at 10% w/v. The total volume of pNIPAAm used was 100 µL. The sol-gel transition temperature of gel, MP/gel, ovaMP/gel, ZIF/gel, and ovaZIF/gel were determined by differential scanning calorimetry (DSC) using a TA Instruments Discovery DSC250 (TA Instruments, New Castle, DE, USA). DSC analysis was performed on samples heated in hermetically sealed aluminum pans from -20 °C to 60 °C at a rate of 10 °C/min under a nitrogenous atmosphere. The changes in sol-gel transition temperatures were determined by the endothermic heat flow peak in the resulting DSC curve.

### Intraocular Biodistribution of Ovalbumin in Rabbits

Our study was approved by the University of Pittsburgh Institutional Animal Care and Use Committee (IACUC Protocol #22099604, “Ocular distribution of anti-angiogenic drug delivery in a healthy rabbit model”). Male New Zealand White rabbits (4-6 months) were purchased from Envigo (Somerset, NJ, USA). The following studies were carried out in accordance with the Association for Research in Vision and Ophthalmology (ARVO) Statement for the Use of Animals in Ophthalmic and Vision Research.

Prior to intravitreal injection (IVT) or instillation of tPH formulations, each rabbit underwent resection of the nictitating membrane of the right eye. Briefly, the rabbits were anesthetized intravenously via the marginal ear vein with 10 mg/kg ketamine and 1 mg/kg xylazine. To the right eye, a single topical drop of 0.5% proparacaine (Bausch + Lomb, Bridgewater, NJ, USA) was administered before removal and cauterization. A scalpel was used to cut the membrane, and a cauterizer was used to seal the site. Following the procedure, a single topical drop of 0.3% tobramycin (Bausch + Lomb, Bridgewater, NJ, USA) and 1% prednisolone acetate (Pacific Pharmaceuticals, Inc, Rancho Cucamonga, CA, USA) were immediately administered. The eyes were observed over 4 days for infection and inflammation, with daily drops of tobramycin and prednisolone acetate being administered.

Baseline measurements of intraocular pressure (IOP) were taken by tonometry (TonoVet Plus, Icare, Finland) once the nictitating membrane resection had healed, at approximately 5-7 days post procedure, and again immediately before sacrifice at each time point, for both the treated eye and untreated eye. Rabbits (N=5 per group, per timepoint) were randomly assigned to the following experimental groups: an intravitreal injection (IVT) of 50 µL of 10 mg/mL ovalbumin solution, a topical application of 10%w/v ovaMP/gel, a topical application of 1% w/v ovaZIF/gel, or a topical application of 10% w/v ovaZIF/gel. ^39,49,50^ Treatment was applied into the lower conjunctival fornix of the right eye (OD) only and the left eye (OS) was used as an untreated internal control. Ocular distribution of ovalbumin was determined at 1- and 3-day for all experimental groups. For 1% w/v ovaZIF/gel, an extended 7-day post-administration assessment was also measured, because of the extended linear release of ovaZIF, to see if ovalbumin concentrations would increase over time.

At each timepoint, 5 rabbits from each treatment group were sacrificed. Immediately prior to sacrifice, 1 mL of whole blood was taken from each rabbit. Rabbits were then anesthetized via marginal ear vein injection of ketamine (10 mg/kg) and xylazine (1 mg/kg). Euthanasia was achieved via marginal ear vein injection of Euthasol solution (390 mg/mL sodium pentobarbital, 50 mg/mL phenytoin sodium). Both eyes were enucleated, frozen in liquid nitrogen, and stored at -80 *°*C. All tissue excisions were performed while the eyes remained frozen to ensure complete collection of fluid from intraocular compartments. The aqueous humor, vitreous humor, and retina-choroid were collected.^51^ The retina-choroid complex was collected by scraping the inner posterior segment gently with a scalpel, then homogenized in lysing buffer in Lysing Matrix D tubes on a FastPrep-24 5G instrument (MP Biomedicals, Irvine, CA, USA). Plasma was collected by centrifuging whole blood at 1000rpm for 10-15 minutes. To prevent cross-contamination between paired eyes, OD and OS eyes were enucleated and dissected with clean instruments and surfaces, with one eye processed at a time, and tissues collected into separately labeled tubes. The concentration of ovalbumin released from each topical delivery platform was measured using an ovalbumin-specific ELISA kit (Egg White Protein ELISA kit, 3M Food Safety, St. Paul, MN, USA).

### Intraocular ZIF Nanoparticle Localization

To visualize ZIF in rabbit ocular tissue, 100 mg of ZIF were resuspended in a solution of 1 mg/mL Nile Red, a hydrophobic fluorescent probe, to incorporate Nile Red into ZIF via passive diffusion (NR-ZIF). The NR-ZIF particle was resuspended in 100 µL of pNIPAAm to create 1% w/v NR-ZIF/gel.

In vivo assessments were performed with New Zealand White Rabbits (N=5). As performed in the biodistribution study outlined above, rabbits underwent resection of the nictitating membrane of the right eye and observed for complications for 4 days. Once resected membrane healed, rabbits were administered 1% w/v NR-ZIF/gel and observed for 7 days. After 7 days, rabbits were sacrificed as performed in the biodistribution study. Both eyes were enucleated and fixed overnight in 4% PFA. After fixation, eyes were washed with 1X PBS, embedded in OCT compound, frozen in liquid nitrogen, and stored in -80 °C until use. Cryosections of 16 µm thickness were obtained using a Leica CM 3050S automated Cryostat (Leica Biosystems, Nussloch, Germany) and mounted on SuperFrost Plus microscope slides (Thermo Fisher Scientific, Waltham, MA USA). Fluorescence images were taken on Olympus SLIDEVIEW VS200 (Olympus, Tokyo, Japan) using the Cy3 channel to observe NR-ZIF particles.

## Statistical Analysis

Results from characterization studies for particles and particle/gel systems are reported as the mean ± standard deviation (N=3). Rabbit IOP (N=5) results are shown as mean ± standard deviation. Biodistribution data were checked for normality with the Shapiro-Wilk test and ovalbumin concentrations were analyzed with a two-way ANOVA and a Tukey’s multiple comparison post-hoc test to compare results between experimental groups in each tissue compartment. Rabbit biodistributions (N=5) are reported as mean ± standard error. All statistical analyses were performed using GraphPad Prism 10. Statistical significance was determined by p-values less than 0.05.

## Results

### Particle-Hydrogel System Characterization

The ovaMPs had a loading capacity of 49.7 µg/mg and an encapsulation efficiency of 36.3%. In comparison, ovaZIF had a loading capacity of 467.7 µg/mg and an encapsulation efficiency of 99.6%. The cumulative release of each particle over 7 days in 1X PBS @ pH 7.4 was also quantified with a Pierce microBCA. In this timeframe, ovaMPs released 280.5 µg and ovaZIF released 110.0 µg. However, ovaMPs exhibited a burst release, with approximately 90% of their 7-day cumulative release occurring within the first day, whereas ovaZIF released approximately 25% of its 7-day cumulative release on the first day (**Figure 1**). Relative to loading, ovaMP released ∼56% of 497 µg and ovaZIF released 2.4% of 4,677 µg encapsulated ovalbumin by day 7. Electron microscopy images of particles (**Supplemental Figures 1 & 2**) can be found in Supplemental Material.

**Figure 1.**
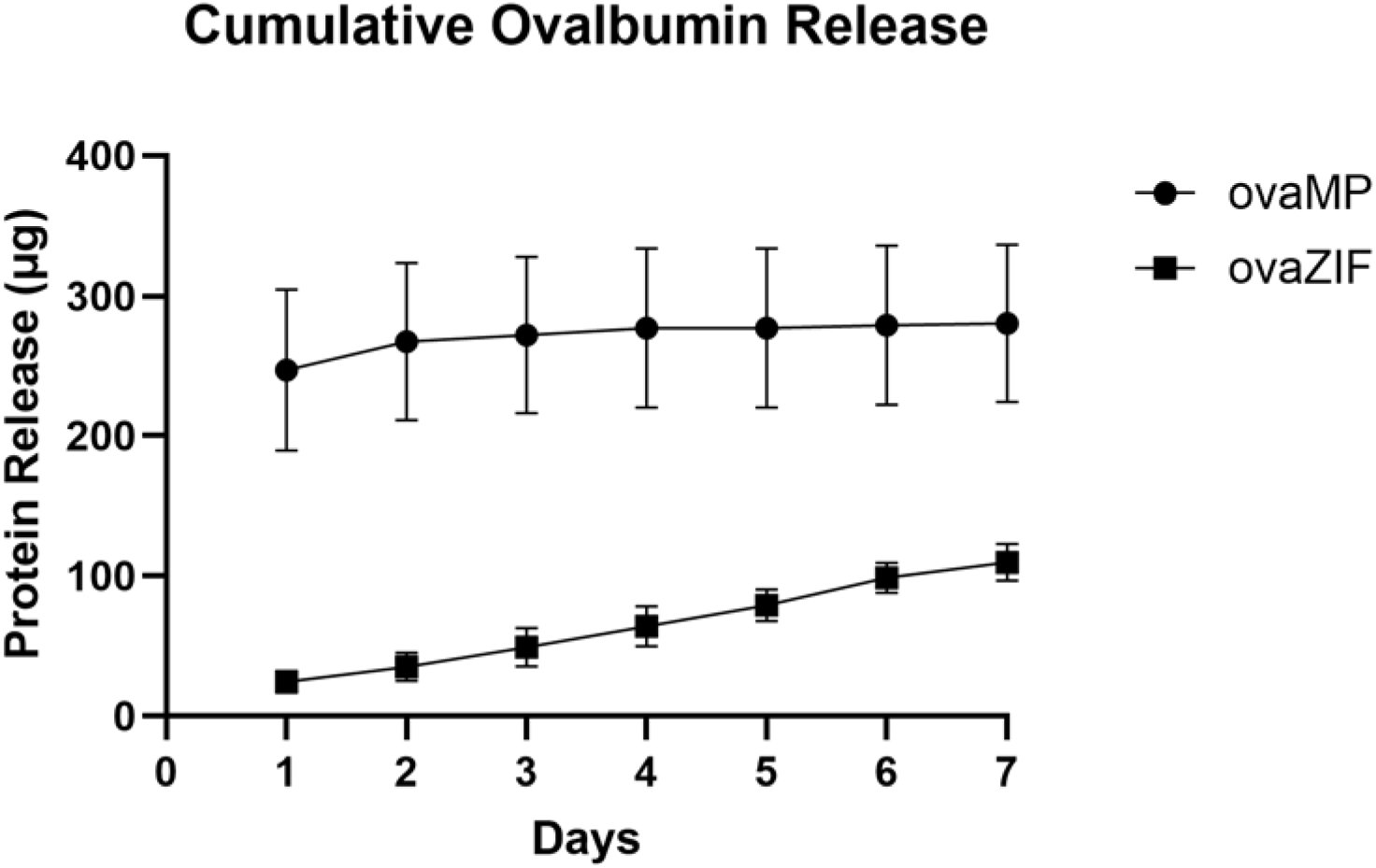
Cumulative in vitro ovalbumin release over 7 days. Mean ± SD, N=3.

After incorporation of the MPs and ZIFs into thermoresponsive pNIPAAm hydrogel, the combined drug delivery system was characterized using DSC to measure changes in sol-gel transition temperature before in vivo studies in a healthy rabbit model. It was observed that the incorporation of MPs or ZIFs into the pNIPAAm hydrogel did not have a large effect on the sol-gel transition temperature (**Figure 2**). Unloaded MP and ZIF shifted the endothermic peak approximately 1 °C higher than pNIPAAm alone (∼32.7 °C), whereas ovaMP/gel shifted it slightly lower (∼32.4 °C) and ovaZIF/gel shifted it to ∼33.0–33.9 °C depending on concentration; all formulations had transition peaks between ∼32.4 and 33.9 °C (**Figure 2**).

**Figure 2.**
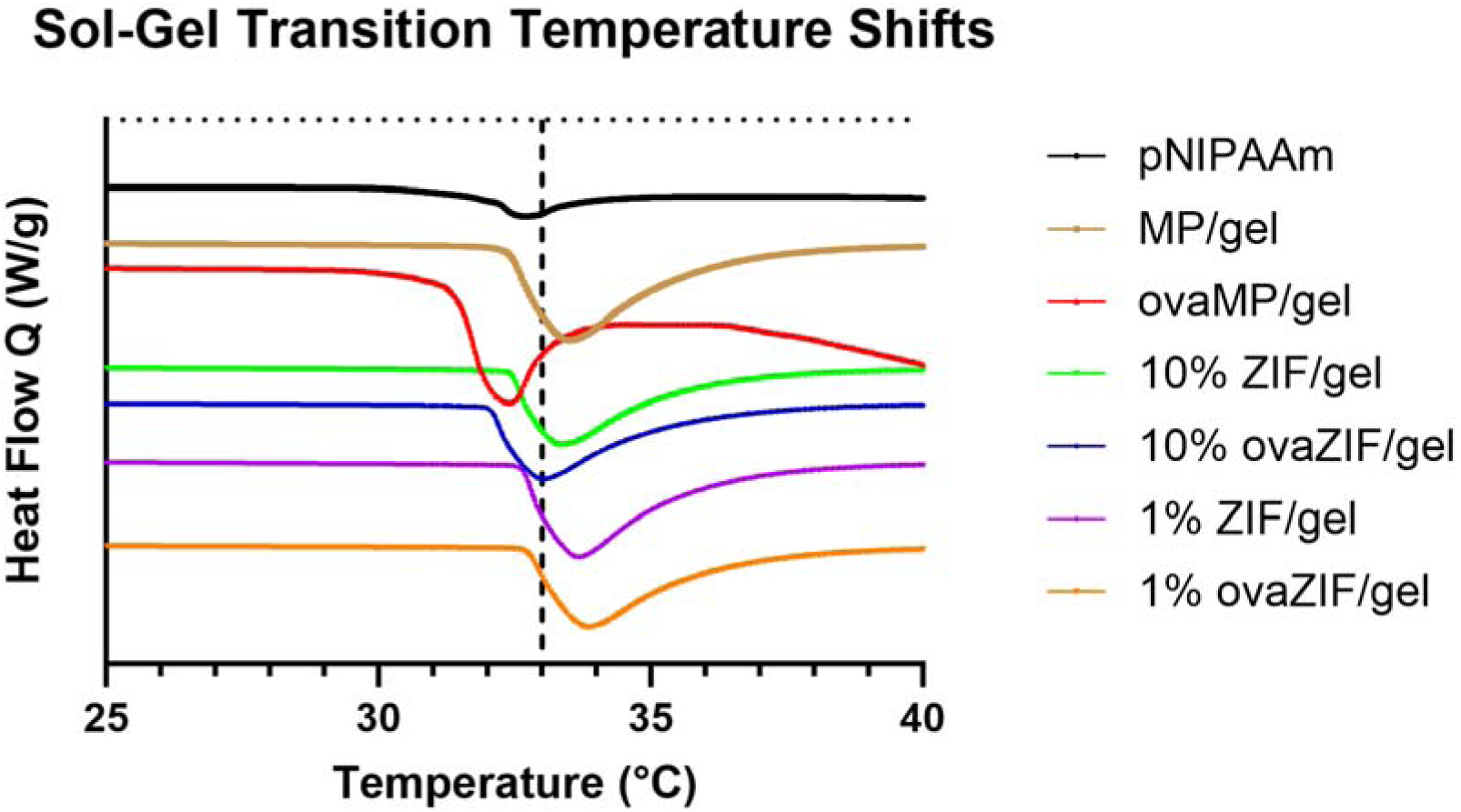
Shift in sol-gel transition temperature of pNIPAAm after incorporation of particles at different concentrations.

### Intraocular Biodistribution of Ovalbumin in Rabbits

For IVT in the OD, 2.41 µg/mL, 37.70 µg/mL, and 132.7 µg/mL of ovalbumin were detected in the aqueous humor, retina-choroid, and vitreous humor, respectively, with plasma levels below detection levels. However, at 3-day post-administration, an increase in accumulated ovalbumin in intraocular tissue was observed with 59.87 µg/mL, 126.78 µg/mL, and 151.37 µg/mL of ovalbumin detected in the aqueous humor, retina-choroid, and vitreous humor, respectively, of the OD with 38.7 ng/mL detected in the plasma (**Figure 3**).

**Figure 3.**
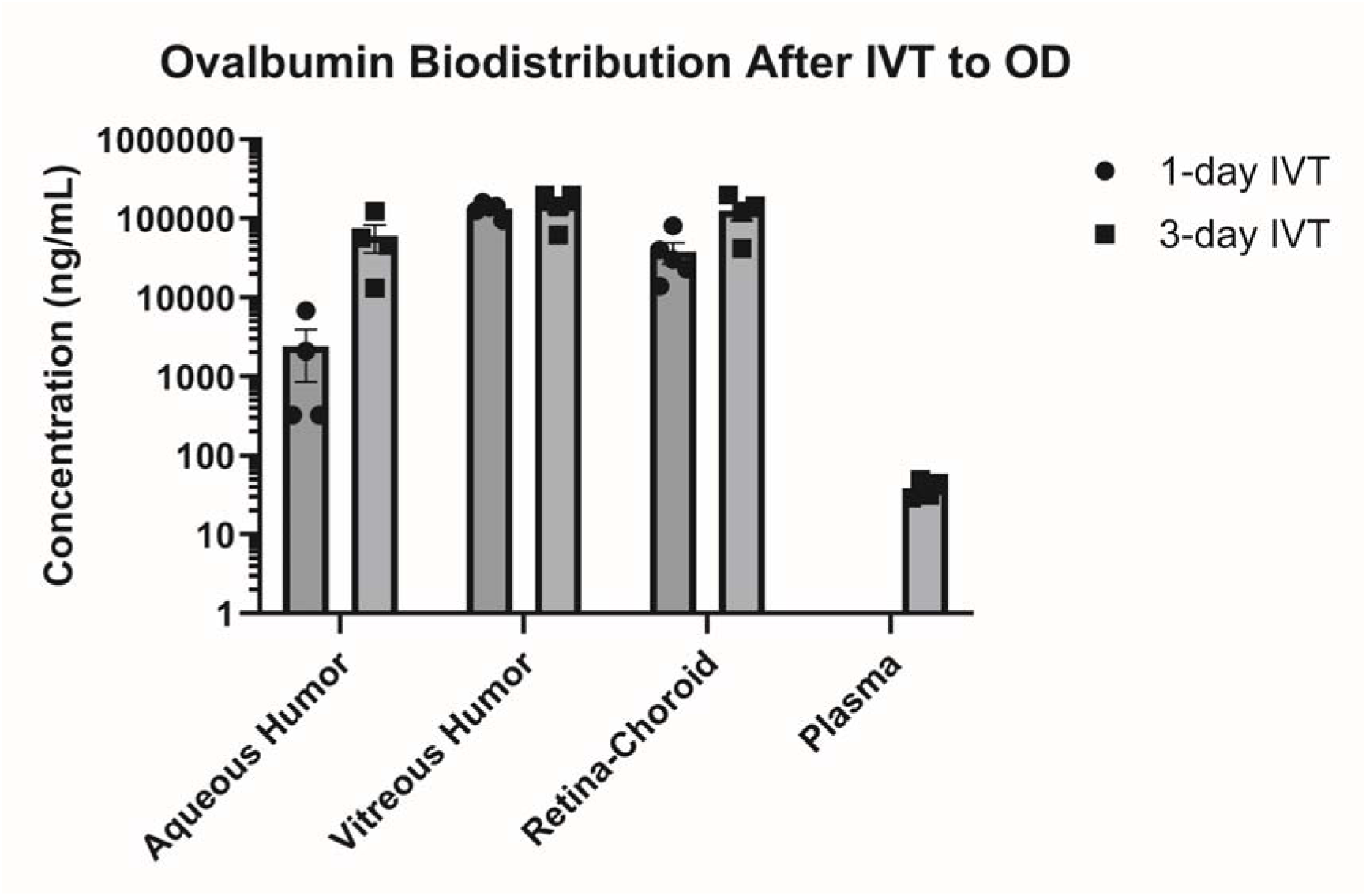
Intraocular ovalbumin biodistribution in the treated eye after intravitreal injection to the treated eye (OD). Mean ± SE, N=5.

Although ovalbumin was only applied to one eye per rabbit, ovalbumin concentrations were also observed in the contralateral eye. At 1-day post-administration, concentrations of ovalbumin in OS of the aqueous humor, retina-choroid, and vitreous humor were 769.60 ng/mL, 173.39 ng/mL, and 458.03 ng/mL, respectively. However, 3-day post-administration, these concentrations fluctuated in the different ocular tissues collected. In the OS aqueous humor, the concentration slightly decreased to 618.06 ng/mL. In the OS retina-choroid complex, the ovalbumin concentration approximately doubled to 354.59 ng/mL. However, in the OS vitreous humor, the ovalbumin concentration decreased to 97.72 ng/mL (**Figure 4**).

**Figure 4.**
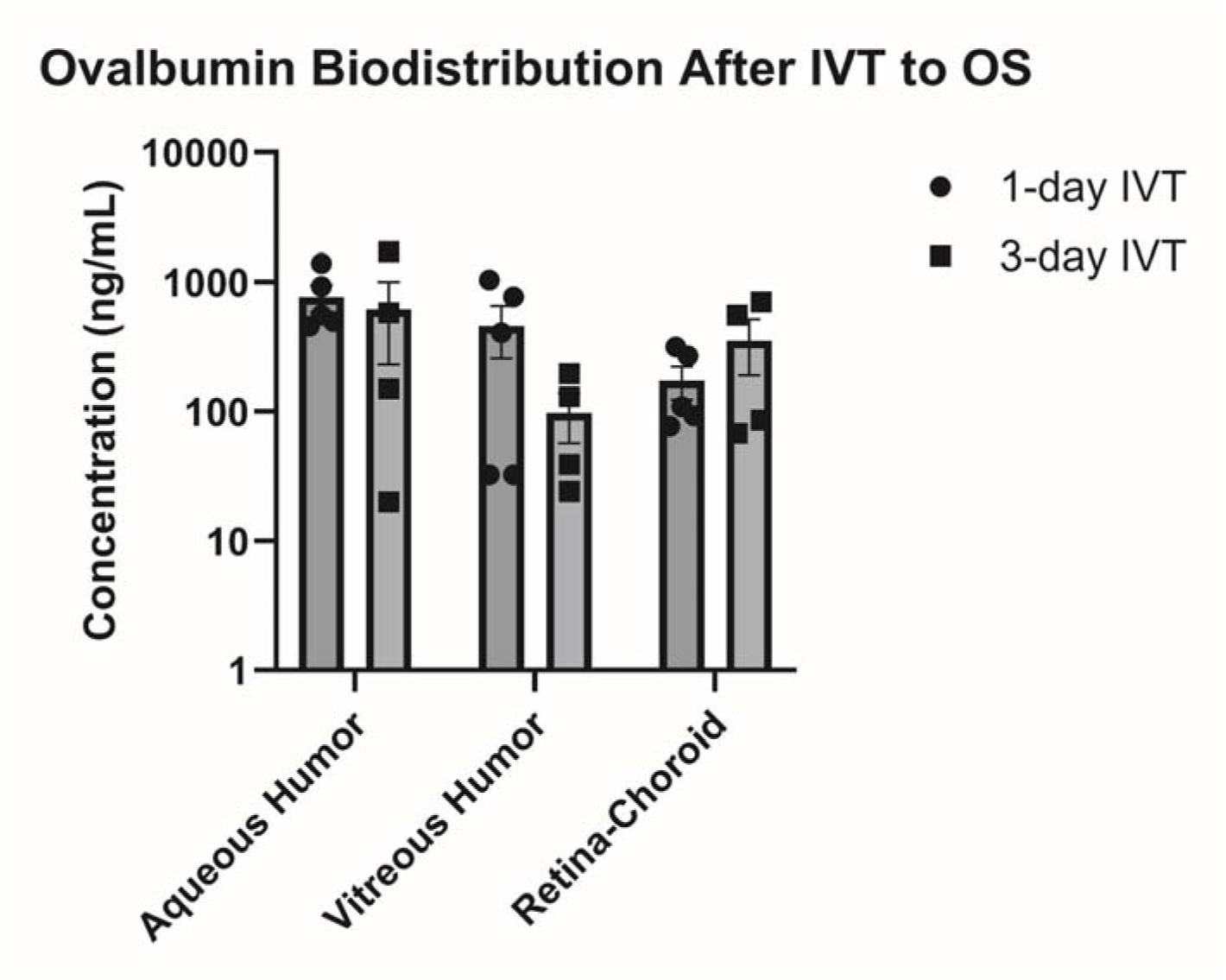
Intraocular ovalbumin biodistribution in the untreated eye (OS) after intravitreal injection to the treated eye. Mean ± SE, N=5.

The 10% w/v ovaMP/gel resulted in the highest measured ovalbumin concentrations in the aqueous humor, retina-choroid, and vitreous humor of all tPH formulations (**Figure 5**). At 1-day post-administration, 98.42 ng/mL, 21.22 ng/mL, and 121.93 ng/mL ovalbumin were detected in the aqueous humor, retina-choroid, and vitreous humor of the OD, respectively. At 3-day post-administration, the OD ovalbumin concentrations in aqueous humor, retina-choroid, and vitreous decreased to 1.72 ng/mL, 8.86 ng/mL, and 1.39 ng/mL, respectively. The administration of 10% w/v ovaMP/gel also led to accumulation in the untreated eye. The concentration of ovalbumin accumulated at 1-day post-administration in the aqueous humor, retina-choroid, and vitreous humor was 79.97 ng/mL, 16.96 ng/mL, and 85.26 ng/mL, respectively. At 3-day post-administration, these values dropped to near 0 ng/mL in all tissue in OS.

**Figure 5.**
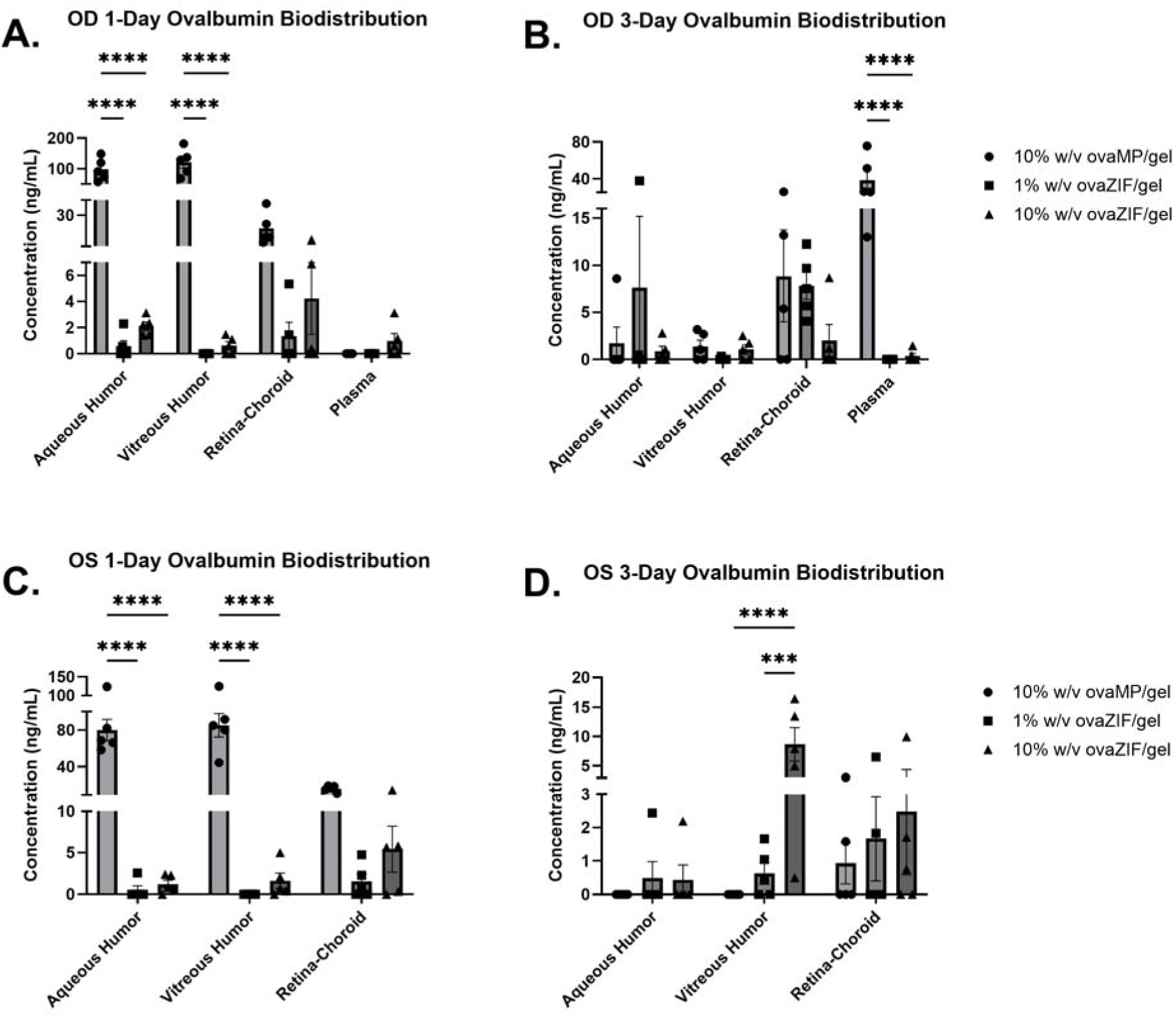
Ocular biodistribution after administration of tPH formulation. Ovalbumin biodistribution in OD after (A) 1-day and (B) 3-day post-administration, and in OS after (C) 1-day and (D) 3-day post-administration. Mean ± SE, N=5.

For ZIF-based tPH formulations, a low accumulation of ovalbumin was observed compared to the PLGA-based tPH (**Figure 5**). At 1-day post-administration, the 10% w/v ovaZIF/gel demonstrated ovalbumin concentrations near the limit of detection of the ELISA kit, with 2.10 ng/mL, 4.23 ng/mL, and 0.64 ng/mL quantified in the aqueous humor, retina-choroid, and vitreous humor, respectively, of the OD. In the contralateral eye, the aqueous humor, retina-choroid, and vitreous humor ovalbumin concentrations were 1.23 ng/mL, 5.43 ng/mL, and 1.65 ng/mL, respectively. At 3-day post-administration, the OD measured concentrations of ovalbumin 0.89 ng/mL, 2.02 ng/mL, and 1.06 ng/mL in the aqueous humor, retina-choroid, and vitreous humor, respectively. The contralateral eye showed an increase in the ovalbumin concentration in the vitreous humor of 8.66 ng/mL. The aqueous humor and retina-choroid showed similar levels of ovalbumin concentration as seen in the OD, with values of 0.44 ng/mL and 2.48 ng/mL, respectively.

In the 1% w/v ovaZIF/gel system, at 1-day post-application, the ovalbumin concentrations in the aqueous humor and retina-choroid were 0.57 ng/mL and 1.36 ng/mL. In the OS, the ovalbumin concentrations were similar with 0.52 ng/mL and 1.54 ng/mL measured in the aqueous humor and retina-choroid, respectively. At 3-day post-administration, an increase in the ovalbumin concentration was observed in OD with 7.65-7.85 ng/mL in both the aqueous humor and retina-choroid. In the OS, ovalbumin concentrations of 0.49 ng/mL, 1.67 ng/mL, and 0.63 ng/mL were quantified in the aqueous humor, retina-choroid, and vitreous humor, respectively. Across these two time points, ovalbumin was undetected in the vitreous humor of the OD. In the OD, at 7-day, 1.50 ng/mL, 2.32 ng/mL, and 0.95 ng/mL ovalbumin were measured in the aqueous humor, retina-choroid, and vitreous humor, respectively. In the OS, ovalbumin concentrations were 1.95 ng/mL, 1.70 ng/mL, and 0.68 ng/mL, for the aqueous humor, retina-choroid, and vitreous humor, respectively (**Supplemental Figure 3**). Of note, the ovalbumin concentrations in the retina-choroid remained consistently above detectable levels over 7 days post-administration of the 1% ovaZIF/gel delivery system.

In comparing the protein accumulation in intraocular tissue of the different tPH formulations, statistically significant differences were seen in the OD and OS aqueous humor and vitreous humor at 1-day post-administration between ovaMP/gel and 1% w/v ovaZIF/gel and 10% w/v ovaZIF/gel (p < 0.0001). A statistically significant difference was also observed in the plasma of rabbits 3-day post-administration. Significantly higher concentrations (p < 0.0001) of ovalbumin were quantified in plasma from 10% w/v ovaMP/gel compared to ovaZIF/gel groups (38.31 ng/mL v. 0.19 ng/mL, respectively). The 10% w/v ovaZIF/gel showed statistically significant higher concentrations of ovalbumin accumulation in the OS vitreous humor 3-day post-administration when compared to 1% w/v ovaZIF/gel (8.66 ng/mL v. 0.63 ng/mL, p < 0.001) and 10% w/v ovaMP/gel (8.66 ng/mL v. 0 ng/mL, p < 0.0001) (**Figure 5**).

### Intraocular Pressure

Intraocular pressure was measured in both eyes before and after administration as an indicator of short-term tolerability. In all groups and at both time points, mean IOP in the treated and contralateral eyes remained below the upper bound of the normal range (dotted line), and no IOP elevation above this range was observed following IVT or any tPH formulation (**Supplemental Figure 4**).

### Intraocular ZIF Nanoparticle Localization

Fluorescent imaging was used to observe the localization of NR-ZIF in ocular tissue. Discrete fluorescent puncta can be observed at different depths of the sclera of treated eyes. Particles could not be discerned in the retina due to autofluorescence. Puncta could be seen more diffused in the sclera and anterior segment clearance pathway of the contralateral eye (**Supplemental Figure 5**).

## Discussion

Topical delivery of protein therapeutics to the posterior segment remains a significant challenge because of rapid precorneal clearance and the presence of multiple anatomical and physiological barriers that restrict intraocular transport^13,15,22,52^. In this study, we evaluated two tPH formulations designed to increase ocular surface residence time and provide sustained release of a model protein following topical administration. Our findings demonstrate that measurable levels of ovalbumin could be detected in posterior ocular tissues following a single topical administration, suggesting that tPH formulations warrant further investigation as a step toward noninvasive protein delivery to the posterior segment.

Both formulations combined protein-loaded particles with a thermoresponsive pNIPAAm hydrogel which has previously been shown to provide prolonged ocular surface retention.^33,39^ Incorporation of either PLGA microparticles or ZIF nanoparticles did not substantially alter the gelation behavior of the hydrogel, indicating that tPH formulations can be fabricated without compromising the temperature-responsive properties required for topical administration and retention within the conjunctival fornix. In addition, no formulation raised IOP above the normal range at either time point, supporting short-term tolerability (**Supplemental Figure 4**).

The two particle systems exhibited markedly different loading and release characteristics. ZIF nanoparticles demonstrated substantially higher protein loading than PLGA microparticles, consistent with the high internal surface area and porous structure of the framework. However, the in vitro release studies revealed important differences in release behavior. PLGA microparticles exhibited a pronounced early burst release and released a greater cumulative mass of ovalbumin over the 7-day study period, whereas ZIF nanoparticles demonstrated a slower and more gradual release profile. These differences are important when interpreting the in vivo biodistribution results, as tissue exposure reflects not only transport across ocular barriers but also the quantity and rate of protein release from each carrier system.

Among the topical formulations evaluated, the PLGA-based formulation produced the highest measured ovalbumin concentrations within ocular tissues at early time points. In contrast, the ZIF formulations generally produced lower tissue concentrations. Rather than indicating superiority of one carrier over the other, these findings suggest that release kinetics strongly influence the resulting biodistribution profile. The PLGA formulation appears to favor higher initial exposure. Because only the 1% w/v ovaZIF/gel group was assessed at 7 days, the duration of exposure could not be compared between carriers. Additional optimization of particle loading, formulation composition, and dosing schedules will be necessary to determine which profile is most advantageous for therapeutic applications.

A notable observation was the detection of ovalbumin within untreated contralateral eyes across multiple experimental groups. Similar findings have been reported in studies evaluating ocular pharmacokinetics following both topical and intraocular administration.^53,54^ The presence of ovalbumin in contralateral tissues suggests that systemic redistribution may contribute to ocular exposure following administration. Protein entering the systemic circulation through conjunctival absorption or nasolacrimal drainage may subsequently reach the fellow eye through the ocular vasculature^16,55,56^. However, the magnitude of fellow-eye exposure in this study was substantial. Following 10% w/v ovaMP/gel, 1-day concentrations in the contralateral aqueous and vitreous humor (79.97 and 85.26 ng/mL) approached those in the treated eye (98.42 and 121.93 ng/mL), and following 10% w/v ovaZIF/gel, the 3-day contralateral vitreous concentration (8.66 ng/mL) exceeded that of the treated eye (1.06 ng/mL). Fellow-eye concentrations after IVT (97.72–769.60 ng/mL) were also considerably higher than the aqueous and vitreous humor concentrations reported in the fellow eye after intravitreal bevacizumab in rabbits^57,58^, and in some groups exceeded concurrent plasma concentrations, which is difficult to explain by systemic redistribution alone. Transfer of formulation to the fellow ocular surface, for example via nasolacrimal drainage or grooming, may also contribute. Steps were taken to avoid contamination of tissues or samples from the paired eye (see Methods). Because fellow-eye concentrations were often comparable to those in the treated eye, the posterior-segment exposure observed here cannot be attributed primarily to local anterior-to-posterior or transscleral transport from the ocular surface. Consequently, the concentrations measured in posterior tissues likely reflect contributions from both direct ocular transport and systemic redistribution. The relative contribution of each pathway remains unclear and warrants further investigation in future studies specifically designed to distinguish local transport from systemic exposure.

Following IVT, ovalbumin concentrations in the treated eye were higher at 3 days than at 1 day in all compartments, most notably in the aqueous humor (2.41 to 59.87 µg/mL). Macromolecules injected into the vitreous are eliminated predominantly by the anterior route, diffusing toward the posterior chamber and leaving the eye with aqueous humor outflow, so aqueous humor concentrations can continue to rise for several days as protein redistributes from the vitreous depot.^59^ Consistent with this, aqueous humor concentrations of intravitreal bevacizumab in rabbits peak approximately 3 days after injection.^53^ Because separate cohorts of animals were sampled at each time point, inter-animal variability in injection placement or reflux at the injection site may also have contributed to the higher 3-day values in the vitreous humor and retina-choroid.

Although relatively few studies have evaluated particle-hydrogel systems for topical delivery of proteins to the posterior segment, several nanoparticle-based approaches have demonstrated the feasibility of achieving retinal exposure following topical administration. Liposomal formulations, mucus-penetrating particles, cell-penetrating peptide systems, and anti-aggregation formulations have each been reported to enhance posterior-segment delivery of biologics and macromolecules.^24–30^ Collectively, these studies support the concept that topical delivery to the posterior segment is achievable when sufficient ocular surface residence and tissue permeability are attained.

The present study differs from many prior approaches in that it combines prolonged ocular surface retention with controlled release from embedded particulate carriers. Rather than relying solely on enhanced permeability or repeated daily dosing, the particle-hydrogel platform is designed to maintain drug at the ocular surface for extended periods while gradually releasing payload from a localized depot. The detection of ovalbumin within the retina-choroid complex and vitreous humor following a single administration supports the potential utility of this strategy and provides a foundation for future optimization using therapeutic proteins.

Several limitations should be considered when interpreting these findings. First, although fluorescent imaging suggested the presence of ZIF-associated signal within scleral tissue, substantial ocular autofluorescence limited quantitative assessment of particle localization. Future studies employing alternative fluorophores, elemental mapping techniques, or electron microscopy-based approaches could provide more definitive evidence regarding particle transport pathways.

Second, biodistribution assessments were limited primarily to 1- and 3-day time points. While measurable ovalbumin concentrations were detected within posterior tissues, longer-term studies are needed to determine the duration of exposure achievable with these formulations and to evaluate the effects of repeated administration. Such studies will be important for defining dosing strategies relevant to chronic retinal diseases.

Third, ovalbumin was selected as a model protein rather than a therapeutic protein. Although ovalbumin is frequently used as a surrogate macromolecule because of its size and analytical tractability^42,60,61^ , differences in charge, structure, stability, and tissue interactions may influence ocular transport behavior. Consequently, the present findings should be interpreted primarily as evidence of protein biodistribution rather than direct evidence of therapeutic delivery. Future studies should evaluate therapeutic biologics, including anti-VEGF agents and gene therapy-associated proteins, to determine the translational potential of these systems.

In summary, a single administration of either tPH formulation produced measurable ovalbumin signals in posterior ocular tissues, with higher early concentrations detected from the PLGA-based formulation and substantial distribution of ovalbumin to the untreated contralateral eye. Distinct biodistribution profiles were observed between formulations, consistent with differences in their in vitro release.

The observation of protein accumulation within the retina-choroid complex and vitreous humor following topical administration supports continued investigation of sustained-retention particle-hydrogel platforms as a step toward a topical alternative to intravitreal injection. Future studies focused on therapeutic proteins, optimized formulations, repeated dosing paradigms, and pharmacodynamic outcomes, as well as study designs that distinguish local ocular transport from systemic or contralateral redistribution, will be essential to determine whether these systems can ultimately provide clinically meaningful treatment of retinal disease.

## Acknowledgments

The work in this study was supported by the Eye and Ear Foundation of Pittsburgh, an unrestricted grant from Research to Prevent Blindness, NIH CORE P30 EY008098. This project used the services of the University of Pittsburgh Center for Biological Imaging. Lastly, two authors (P.A.H and J.H.W) were supported in part by a T32 NIH training grant (5T32EY017271).

## Author Contributions

Phillip A. Harding: Conceptualization, Formal Analysis, Investigation, Methodology, Validation, Visualization, Writing – original draft, review & editing; Xin Fan: Investigation, Writing – review & editing; James H. Westbay: Investigation, Writing – review & editing; Hend Abdelmohsen: Investigation, Writing – review & editing; Morgan V. DiLeo: Conceptualization, Formal Analysis, Methodology, Funding acquisition, Supervision, Writing – original draft, review & editing

## Commercial Relationships Disclosure

All authors have no conflict of interest.

