## Supplemental Material for "Evaluation of Topical Particle-Hydrogel Ocular Delivery Systems for Protein Delivery to the Posterior Segment"

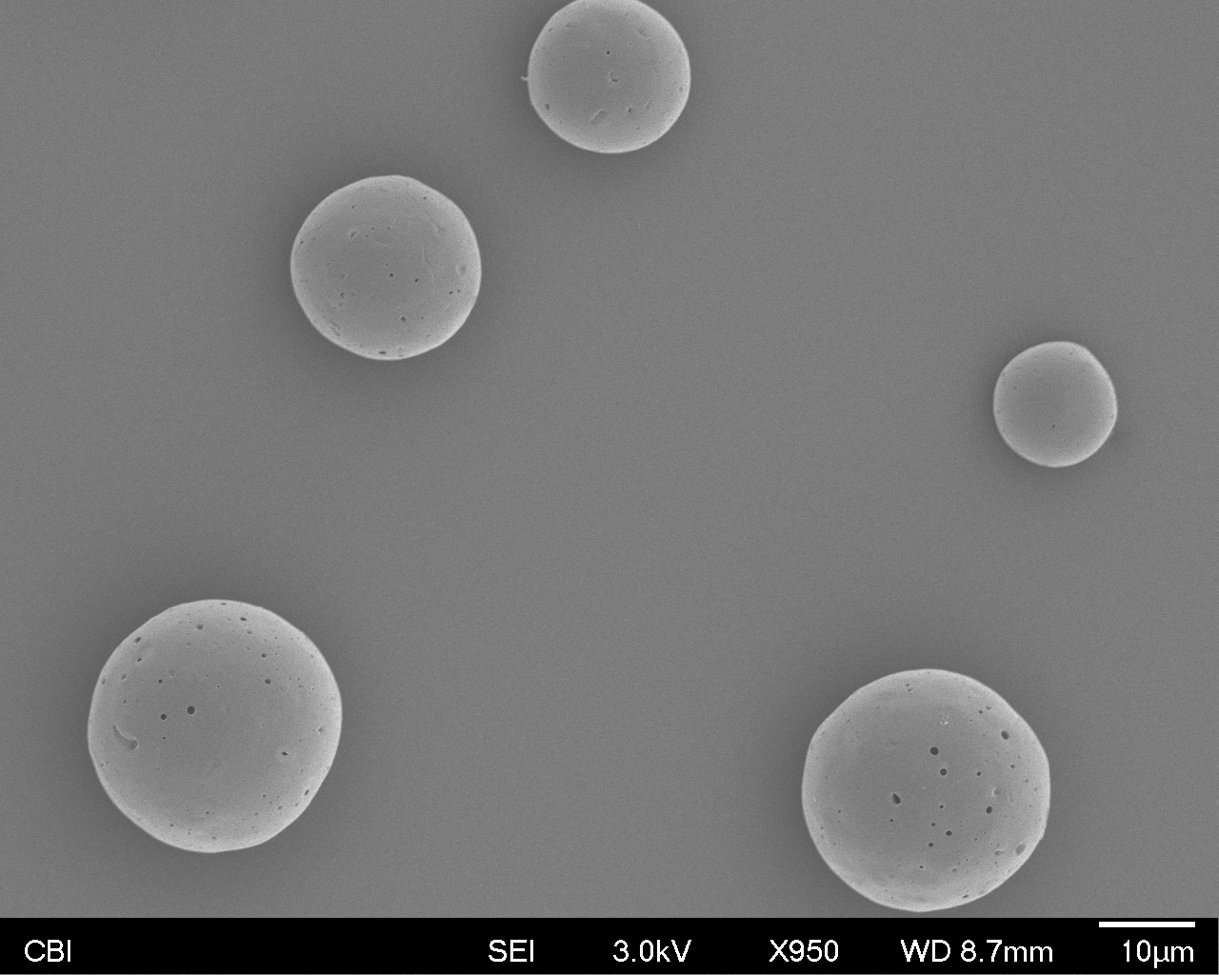

**Supplemental Figure 1**. Scanning electron microscope image of ovalbumin-loaded PLGA microparticles (ovaMPs). Scale bar = 10 µm.

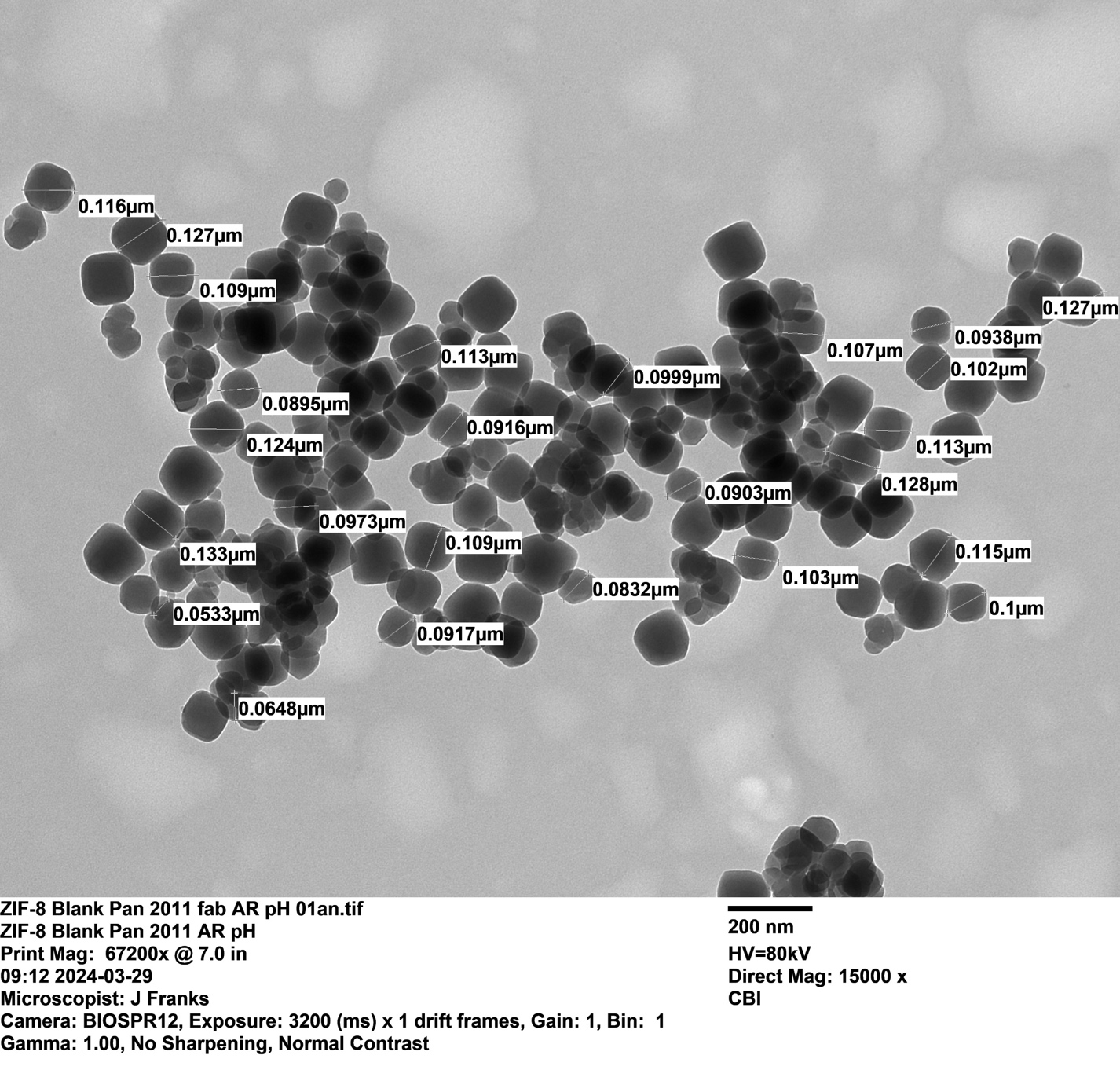

**Supplemental Figure 2**. Transmission electron microscope image of blank ZIF nanoparticles. Scale bar = 200 nm.

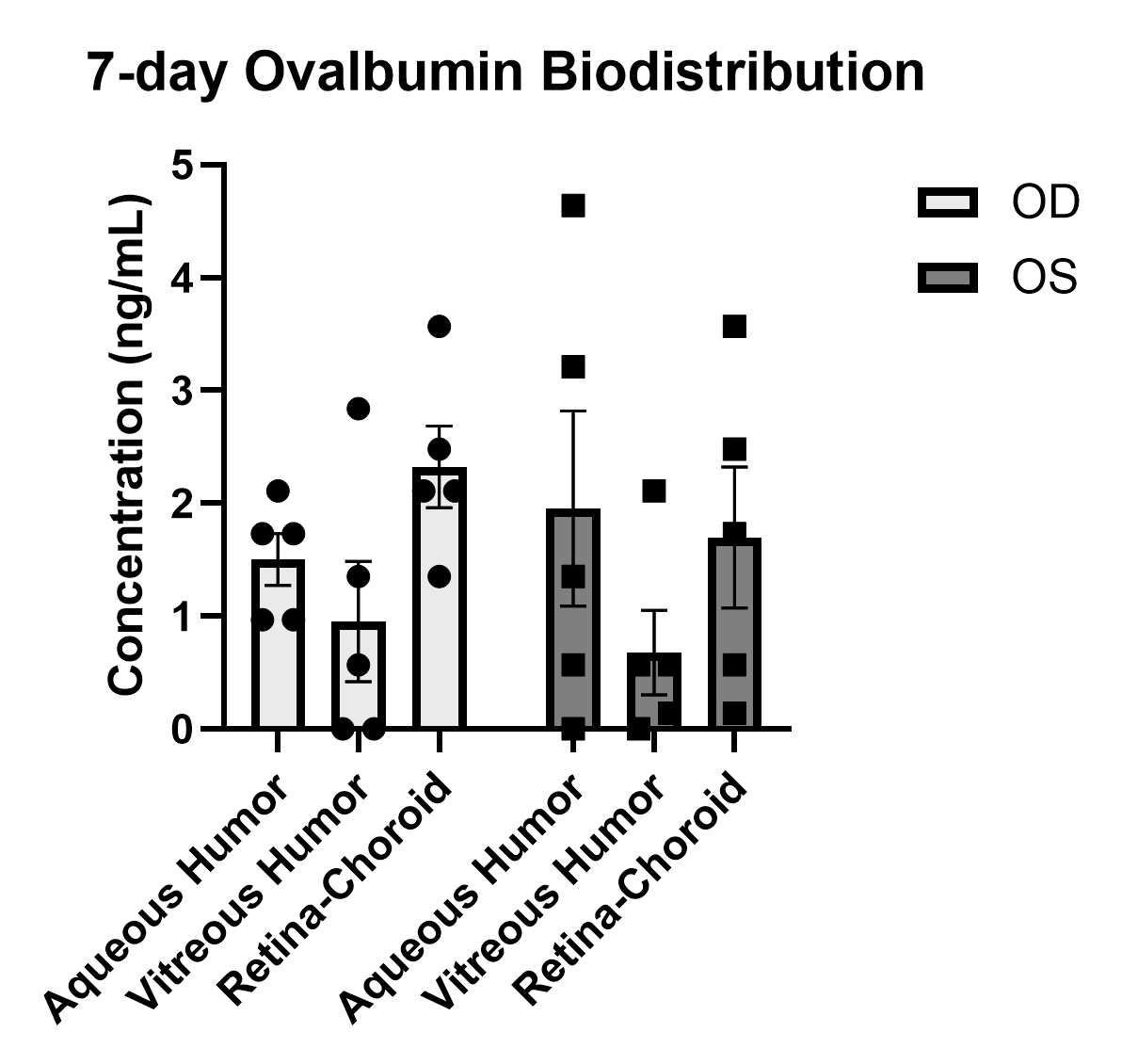

**Supplemental Figure 3.** Intraocular biodistribution of ovalbumin from 1% w/v ovaZIF/gel after 7 days. Mean ± SE, N=5.

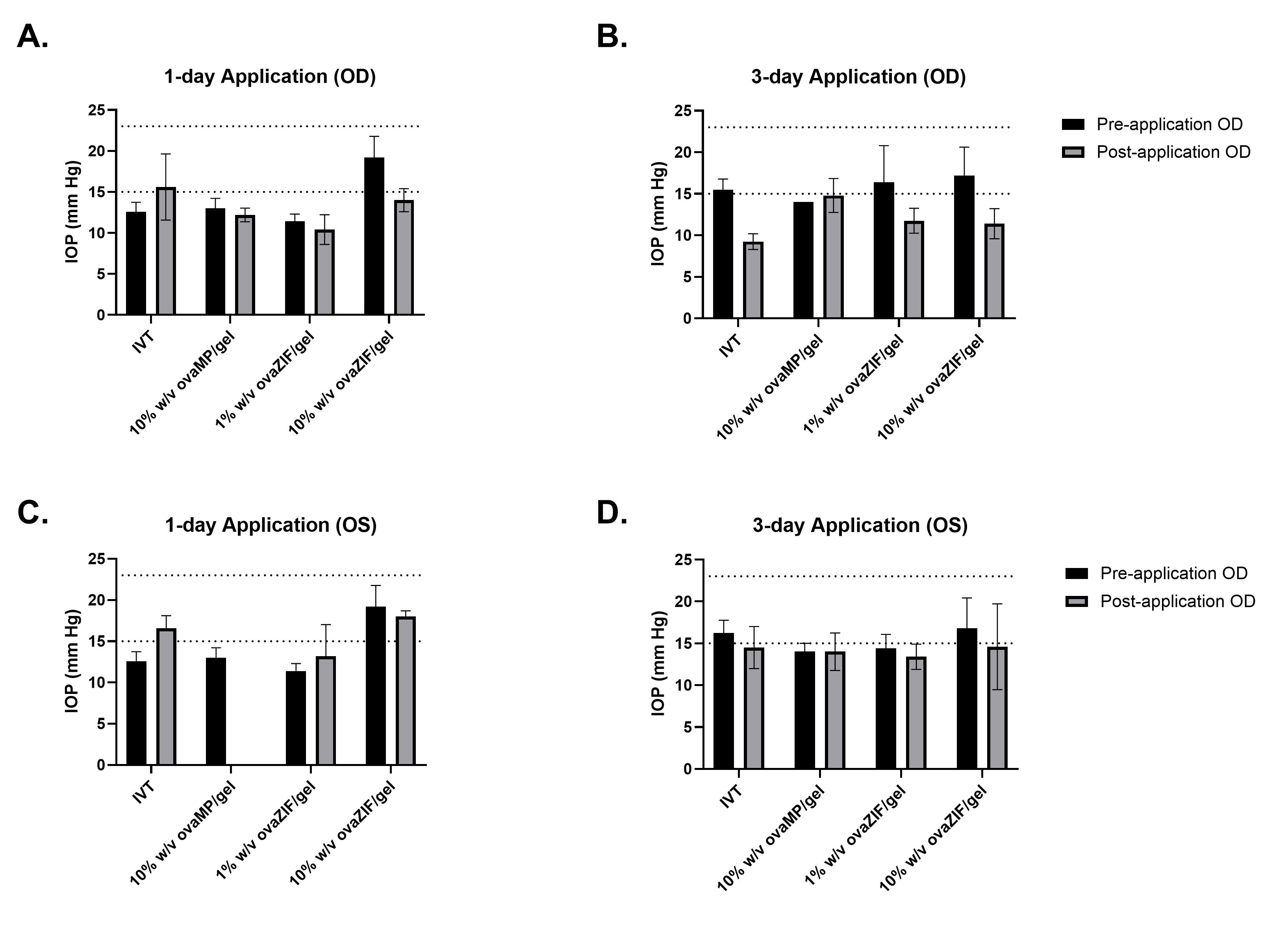

**Supplemental Figure 4**. IOP was measured as an indicator of short-term tolerability. Dotted lines indicate the normal rabbit IOP range (15-22 mm Hg). Mean ± SD, N=5.

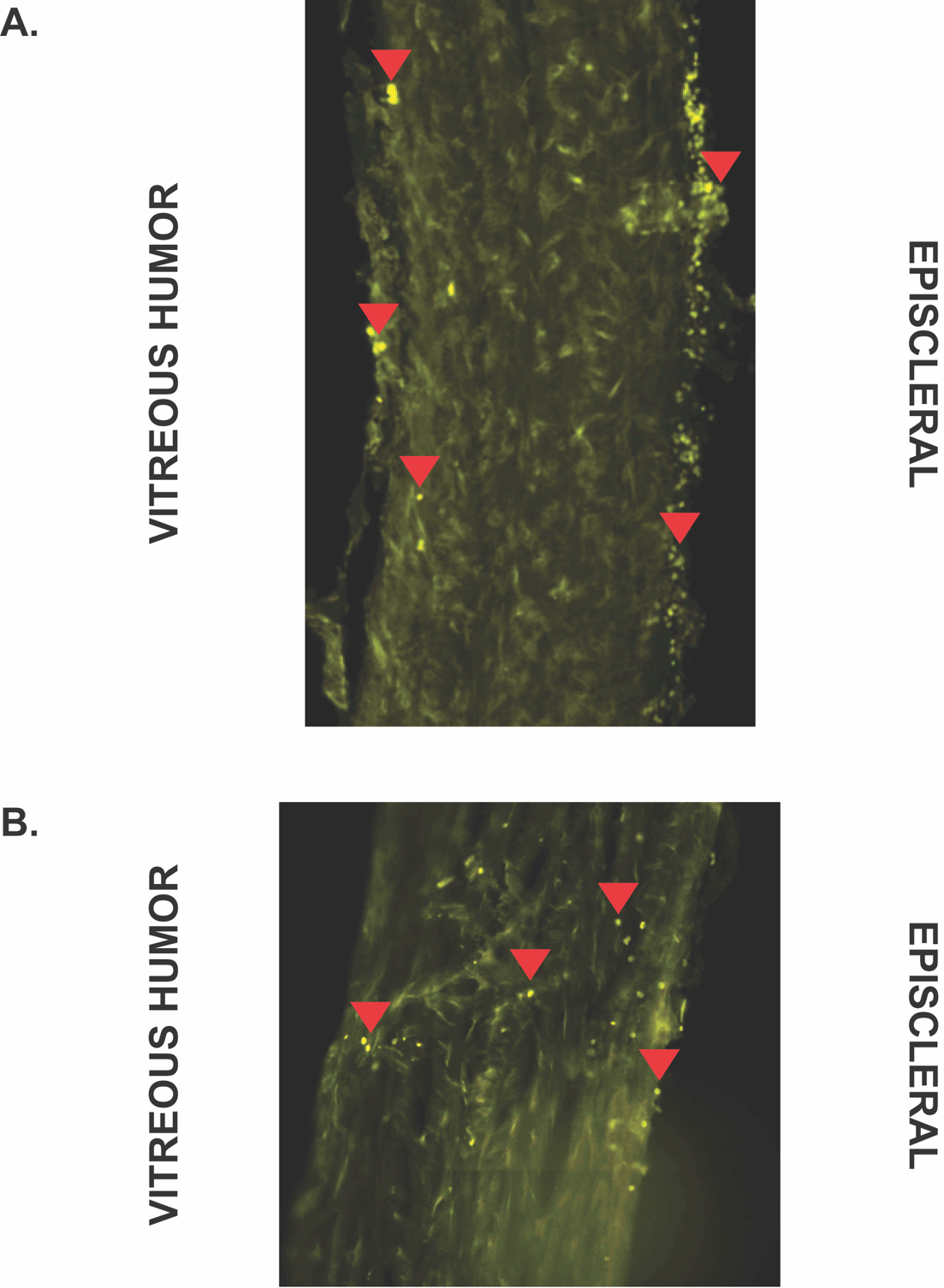

**Supplemental Figure 5**. Representative fluorescence images of rabbit ocular tissue after installation of 1% w/v NR-ZIF/gel to the right eye. (A) Image of the contralateral eye with puncta seen on the episcleral side. (B) Image of the treated eye with puncta seen throughout the tissue.
